# Continuous video tracking reveals daily locomotor rhythms in the aphid pest *Rhopalosiphum padi* when feeding on an artificial diet

**DOI:** 10.64898/2026.12.20.775611

**Authors:** Daniel Kunk, Vamsi Nalam

## Abstract

Aphids are a globally distributed group of crop pests that can cause yield losses through both direct damage and the transmission of plant viruses and disease. Both insects and plants are known to display daily rhythms in many aspects of their physiology and behavior. However, because aphids are entirely reliant on host plants for their survival, it remains unclear whether certain rhythms are truly endogenously sustained or merely responses to host plant cues. Previous research studying the locomotion behavior of the pea aphid (*Acyrthosiphon pisum*) on artificial diets showed that aphids display diurnal rhythms even in the absence of host plant cues. However, this research used the *Drosophila* Activity Monitor (DAM) system, which may be insufficient for studying individual aphid locomotor activity as they are typically immobile and give live birth to motile nymphs. Here, we recorded the activity of apterous bird cherry-oat aphid (*Rhopalosiphum padi*) adults feeding on artificial diet in both light-dark (LD) and continuous darkness (DD) using video tracking methods. Aphids were recorded top-down in an arena using near infrared videography and the pose-estimation software SLEAP was used to track individual abdomens over 96 hours of recording. In DD, aphids survived significantly longer, with 70.8% alive at the end of the 96-hour recording compared with 34.7% in LD. At the population level, aphids in LD were 1.83× more active during the photophase than the scotophase, whereas in DD the difference between the subjective photophase and scotophase was smaller (1.26×) and not significant. Lomb-Scargle periodograms detected a significant rhythm within the 20–28-hour search window in the majority of aphids in both LD (70.6%) and DD (87.2%), with median peak periods of 23.10 and 23.66 hours, respectively. Peak activity occurred during the photophase in LD (median acrophase, ZT 7.16) and shifted later into the subjective photophase in DD (CT 11.65). Together, these findings suggest that when feeding on artificial diets, *R. padi* exhibits diurnal, 24-hour rhythms in locomotor activity in the presence of light-dark cycles that persist, more subtly, under constant darkness. However, the heightened activity and diurnal variation in LD could be partly explained by the general stimulating effect of light and temperature cycles, essentially masking the true endogenous nature of aphid locomotor activity, as temperature varied to a lesser extent in DD. The higher activity in LD could also be explained by an increased degradation of light-sensitive diet ingredients, and the greater mortality of aphids in LD resulted in shorter activity signals for detecting rhythms. Further, because the Lomb-Scargle false alarm probabilities assume uncorrelated noise, the proportions of rhythmic individuals in both light treatments may be inflated and should be interpreted with caution. Alternative computational techniques, such as wavelet analysis, represent a clear next step for analyzing these noisy and dynamic activity datasets. Since these experiments were conducted only on artificial diet, utilizing longer recording windows, recording aphids on both diets and host plants, and extending these methods to other species such as *A. pisum* would allow these dynamics to be understood in greater detail.

## Introduction

Aphids are economically relevant, phloem-feeding plant pests that maintain direct, intimate contact with their host plants for extended durations (Dedryver, Le Ralec & Fabre, 2010). This tight relationship is partly driven by the low nutritional content of phloem sap coupled with the rapid, parthenogenetic reproductive lifestyle of aphids (Douglas, 2006). As a result, aphids take great care in finding suitable host plants, after which they navigate to the phloem sieve elements with their stylet mouthparts and feed for long durations to adequately maintain the nutritional status necessary for survival and reproduction (Douglas, 2003; Powell, Tosh & Hardie, 2006). Because plants and aphids both undergo daily rhythms in many aspects of their biology, it remains an open question how the rhythms present in each party mutually influence the plant-aphid relationship.

Aphids have been shown to display various rhythms at both annual and daily timescales. For example, during the transition to autumn and the shortening of the daily photoperiod, aphids undergo a reproductive transition, giving birth to sexual morphs that will produce overwintering eggs (Marcovitch, 1924; Ogawa & Miura, 2014; Colizzi, Martínez-Torres & Helfrich-Förster, 2023). Across the day, aphids display rhythms at both the physiological and behavioral levels, such as in the gene and protein expression of core circadian clock components and various downstream targets, hatching, honeydew excretion, and pheromone release (Eisenbach & Mittler, 1980; Hodgson & Lane, 1981; Cortés, Ortiz-Rivas & Martínez-Torres, 2010; Joschinski et al., 2016; Barberà, Collantes-Alegre & Martínez-Torres, 2017; Beer et al., 2017; Colizzi et al., 2021; Matsuda, 2023). Since aphids interact with their host plants for long durations, and plants are well known to exhibit various rhythms in their physiology—including in phloem loading, phloem sap quality, and defense (Haydon, Bell & Webb, 2011; Farré & Weise, 2012; Butt, Qayyum & Jones, 2020; Buckley et al., 2023; de Barros Dantas et al., 2023)—experiments have been conducted on artificial diets, thereby attempting to remove the plant’s influence on aphid rhythmicity. Although fewer of these chronobiological studies on artificial diet have been conducted, various behavioral rhythms, such as locomotion and honeydew excretion, have been shown to persist in the absence of the host plant, further suggesting the involvement of a circadian clock driving these endogenous rhythms (Joschinski et al., 2016; Beer et al., 2017).

While these prior experiments conducted in the absence of host plants are foundational to our understanding of daily rhythmicity in aphids, they also have clear limitations. Specifically, our understanding of daily rhythmicity in locomotion is based on a single experiment utilizing the *Drosophila* activity monitor (DAM) system, which quantifies activity as infrared beam breaks per unit time (Pfeiffenberger et al., 2010; Beer et al., 2017). While these systems are useful for *Drosophila* and other motile organisms, their utility in organisms with a largely immobile lifestyle, such as aphids, is less clear (Helfrich-Förster, 2019). Additionally, since aphids give birth to numerous nymphs over the course of their adult lives, these systems, when used over long durations, can only quantify the activity of the adult and its offspring rather than that of a single individual, possibly obscuring true patterns in daily activity. Video tracking represents a useful tool for studying daily locomotor rhythms in aphids; however, the majority of studies employing these methods recorded aphids for fewer than 8 hours, which is not long enough for resolving daily patterns in activity (Kloth et al., 2015; Baz et al., 2025; Huygens et al., 2025; Dorman et al., 2026). Significant advancements in video compression and deep learning-based computer vision techniques have led to the ability to record and track the body parts of multiple organisms in high resolution videos over extended periods (Pereira et al., 2018, 2022; McKenzie-Smith et al., 2025). Together, these developments make it feasible to track the activity of individual aphids across multiple days.

In the current study, we used high-resolution video recordings to quantify the daily locomotor activity of apterous adult *Rhopalosiphum padi* (*R. padi*) individuals, an economically relevant pest of cultivated grains worldwide. Specifically, we set out to address the questions: (i) does *R. padi* display rhythmic patterns in locomotor activity across the 24-hour day, (ii) do these activity rhythms persist even in the absence of light-dark cues, and (iii) what are the temporal dynamics of these rhythms at both the population and individual levels? To answer these questions, aphids were recorded across a continuous 96-hour window while feeding on artificial diet sachets in both light-dark (LD) cycles and constant darkness (DD) to untie the direct effects of environmental light cues from endogenous, circadian clock-driven rhythms in *R. padi* activity—all while in the absence of cues arising from their host plants. To track aphids, we leveraged the SLEAP Python library to train a keypoint detection model that could accurately and rapidly detect the position of individual adults even in the presence of visual artifacts such as nymphs, exoskeletons, and honeydew droplets (Pereira et al., 2022). The locomotor activity of individuals in the photophase and scotophase were then compared between light treatments using generalized linear mixed models. The dominant period of each activity signal was additionally detected with Lomb-Scargle periodograms and harmonic regression was utilized to estimate rhythm parameters. In our study, *R. padi* exhibited a diurnal pattern of activity in LD that persisted in the absence of light cues at the individual level, although the population-level day/night contrasts were reduced. These findings appear consistent with previous studies documenting locomotor activity rhythms in the pea aphid (*Acyrthosiphon pisum*) (Beer et al., 2017). The feasibility of using video tracking methods for resolving daily patterns in additional behaviors, such as honeydew excretion and nymphiposition, is also discussed.

## Materials and Methods

### Colony Maintenance and Plant Growth Conditions

Bird cherry-oat aphid (*R. padi*) colonies were started from apterous females and maintained on two- to three-week-old barley seedlings (*Hordeum vulgare* var. ‘AC Metcalfe’). To maintain the colony, 10 to 20 adults were gently aspirated and swapped onto fresh seedlings every two weeks, when the plants exhibited signs of malnourishment such as wilting and chlorosis, or when the colony plants became overcrowded. For the colony, three barley seedlings were planted equidistantly in square 12.70 × 12.70 × 15.24 cm plastic pots. For the wheat seedlings (*Triticum aestivum* var. ‘Chinese Spring’) used during age synchronization, individual seedlings were potted in 6.60 × 6.60 × 8.73 cm plastic pots. All plants were potted using PRO-MIX BX General Purpose Growing Medium (Premier Tech Horticulture, Quakertown, PA). All plants were reared in 16:8 LD with temperatures oscillating daily between 25 and 19 °C during the photophase and scotophase, respectively. Light intensities during the photophase and scotophase were approximately 3,000 and 0 lux, respectively.

### Aphid Age Synchronization and Experimental Timeline

Aphids were age-synchronized to reduce variability between individuals. Custom plant-aphid cages were made from 50 mL Falcon tubes that were cut at the bottom using a pipe cutter. The hollow tubes were then hot-glued to 25 cm bamboo skewers at a perpendicular angle. The bamboo skewers were inserted into each pot, and the first two leaves of a two- to three-week-old wheat seedling (Zadoks stage 12-13) were gently fed through the Falcon tube (Zadoks, Chang & Konzak, 1974). Five adult aphids were gently aspirated from the colony and added to the tube which was then loosely packed with cotton balls to prevent aphid escape and allow for air exchange. After 24 hours, all adult aphids were removed from the cage leaving only the synchronized nymphs. The nymphs were allowed to develop for 6 to 7 days in their cages in the same environmental conditions described above until they reached adulthood and were subsequently transferred to artificial diet for video recording.

### Artificial Diet and Arena

Artificial diets were generated based on an updated Auclair recipe, with the main modifications being modern substitutes for outdated products (Auclair, 1965). Dry ingredients were weighed and combined in a 2 L Erlenmeyer flask, dissolved in deionized water, stirred at room temperature for two hours, and adjusted to pH 7.6 with 5 M NaOH. The artificial diet was then filter sterilized (0.2 µm) with a bottle-top filter (Nalgene Rapid-Flow, Thermo Scientific, Waltham, MA, USA) in a biosafety cabinet. Aliquots of 10 mL were stored at -20 °C. Artificial diet sachets were generated by stretching parafilm over the bottom rim of a 90 mm petri dish in a biosafety cabinet. Thawed and gently inverted artificial diet (2 mL) was pipetted between the bottom of the petri dish and the parafilm. To prevent air bubbles, petri dishes were held diagonally while the parafilm was further stretched over the bottom rim of the dish. A custom-made acrylic arena designed to fit on top of the artificial diet sachet was created using a laser cutter and 1 mm thick, clear acrylic panels. The arena is comprised of a circle with an 80 mm diameter containing inside it 6 equally spaced oval chambers each with an area of 2.54 cm^2^ (Fig. 1A, Supp. Fig. S1). Two additional rectangular pieces of clear acrylic, approximately 55 cm^2^, were laid on top of the acrylic arena after the addition of aphids. Two of these lids were used instead of one to add weight to the arena, helping to prevent aphids from escaping underneath the arena.

**Figure 1.**
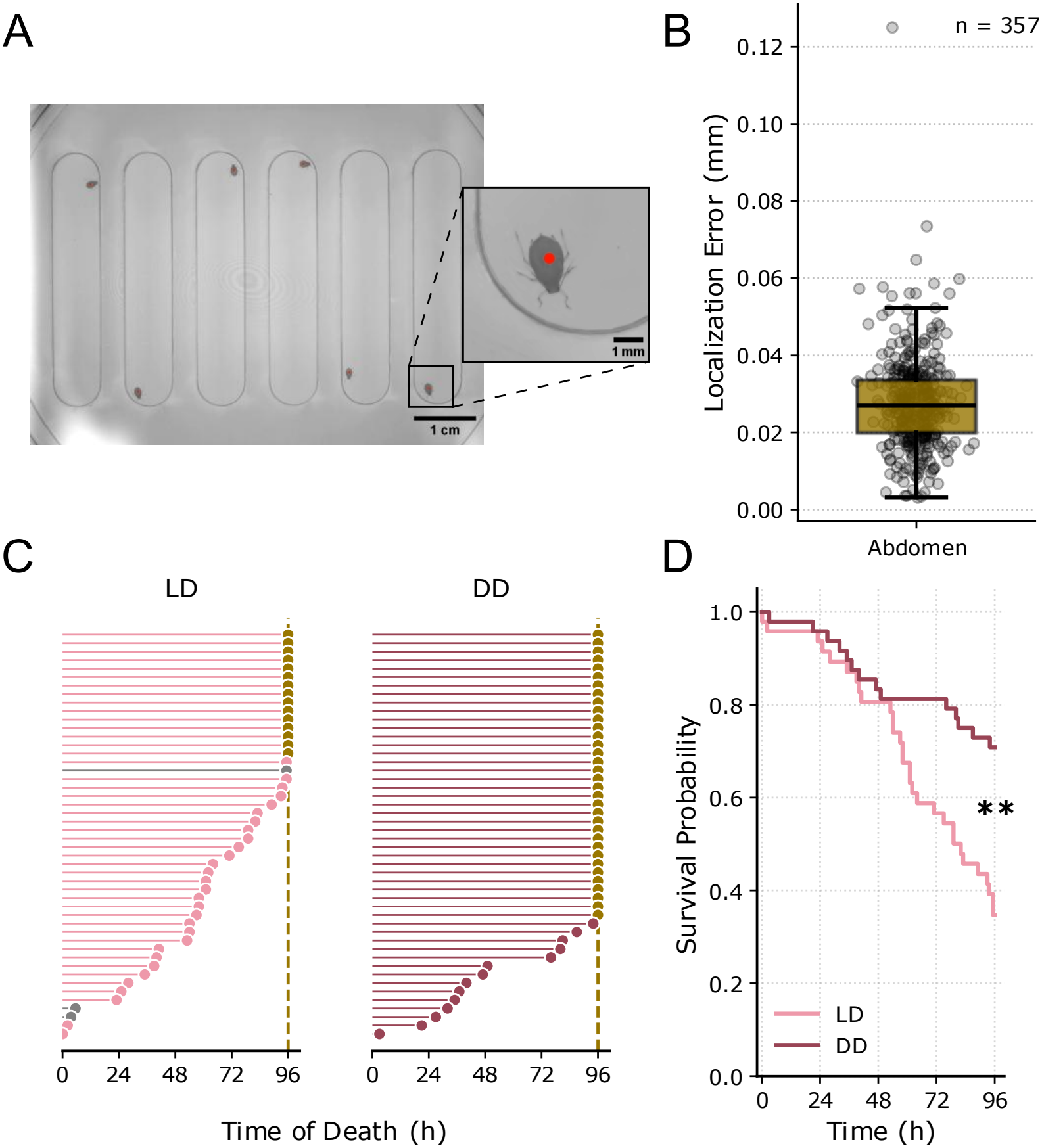
Video tracking validation and the dynamics of *R. padi* survival in light-dark (LD) and constant darkness (DD) treatments over the recording windows. **(A)** Representative frame showing the acrylic arena with each separate chamber containing an apterous *R. padi* adult. This frame was taken from the start of the video recording: LD – video replicate 6. The abdomen keypoints predicted with the SLEAP top-down U-Net model (red points) are overlayed on top of the frame. Additionally, a magnified view highlights the prediction on the sixth aphid in the field of view. Scale bars are displayed as 1 cm and 1 mm in the original and magnified frame, respectively. **(B)** Boxplot displaying the quantification of the localization error (mm) from the validation dataset. Each gray point represents the distance between the ground-truth annotations and the keypoints predicted from the SLEAP model for each instance in the validation dataset. There were *n* = 357 instances of adult abdomens in the validation dataset, representing 10% of the total labelled training data. The gold box represents the median (0.027 mm) and interquartile range (IQR, 0.02-0.03 mm) and the whiskers represent the minimum and maximum within 1.5× the IQR. (**C**) Lollipop plot visualizing the sorted time of death (h) for individual aphids in LD (*n* = 48 total, light red) and DD (*n* = 48 total, dark red). Lollipops with gold points represent aphids that survived the entire recording window, which is denoted by the vertical dashed line. Dark gray lollipops represent aphids who escaped from their chamber during the recording window (*n* = 3 in LD only). (**D**) Kaplan-Meier survival curves comparing the aphid survival probability over the recording window between LD (light red) and DD (dark red) treatments. Asterisks represent a statistically significant difference in survival probability determined by a log-rank test (** *p* = 1.00 × 10^-3^).

### Video Acquisition Pipeline

Videos were acquired using an infrared-sensitive machine-vision camera (FLIR BFS-US-32S4M-C USB3, Teledyne Tech., California, USA) paired with a 35 mm C-mount lens (Catalog no. 67716, Edmund Optics, Barrington, NJ, USA) and an 880 nm bandpass infrared filter with a full width at half maximum of 135 nm (Catalog no. 89834, Edmund Optics, Barrington, NJ, USA). The recording stage was constructed from 2020 (20 mm × 20 mm) T-slot aluminum extrusion configured into an upright rectangular prism resting on its smaller square base. Approximately one-quarter of the total height from the base, four horizontal extrusion braces support a stage that was constructed from a 3 mm thick, opaque white acrylic panel. The corners of this acrylic sheet were laser-cut with 20 mm notches to seat flush within the vertical frame corners. A horizontal extrusion crossbar spanned the top of the frame to position the camera facing downward. Infrared LED strips (SKU no. 7041.850.5M, Waveform Lighting, Vancouver, WA, USA) were soldered together and mounted inside aluminum LED strip channels with 1 mm thick U-shaped acrylic domes. These LED light fixtures were mounted both above and below the stage to deliver uniform, diffused illumination. The top and bottom LED arrays were wired to independent flicker-free PWM dimmers (SKU no. 3081, Waveform Lighting, Vancouver, WA, USA), allowing control of each lighting zone. Power was distributed from a single 12 V DC power supply (SKU no. 3091, Waveform Lighting, Vancouver, WA, USA) to both dimmers in parallel using three-way WAGO connectors (Item no. 221-413, WAGO, Minden, East Westphalia, Germany). By using this combination of camera, filter, and illumination, the picture quality during the photophase and scotophase were identical (Supp. Fig. S1).

The artificial diet sachet and arena were placed onto the stage before recording and aligned in the camera’s field of view. Apterous adults were added to the arena one-by-one using a paintbrush, and the two clear acrylic lids were slid onto each chamber after placement to prevent each aphid from escaping. Videos were acquired utilizing a public fork of the campy library developed by Kyle Severson (github.com/ksseverson57/campy) which was modified to work with the specific video camera employed in our experiments (github.com/dankunk/campy/tree/AV1). Continuous 96-hour videos were acquired at 60 frames per second (FPS) and saved to disk as hour-long .mp4 files. Videos were compressed in real time with H.265 encoding (HEVC/NVENC) utilizing a constant quality parameter of 27 and the ‘slow’ preset. Each compressed hour-long video file was approximately 0.5–1 GB in size. The recording computer utilized was a Dell Intel Xeon W5-2545 workstation paired with 128 GB of RAM and an NVIDIA RTX 4000 Ada GPU. Experimental photoperiod was controlled by keeping the recording stage inside of a Mylar growth tent with grow lights automated using an Arduino Uno Rev3 and a DS3231 RTC module (Product ID 5188, Adafruit, Brooklyn, NY, USA) that was synchronized to the same clock time as the recording computer. This microcontroller triggered an AC outlet relay (SKU no. COM-14236, Sparkfun Electronics, Niwot, CO, USA) turning the overhead grow lights on or off. Constant darkness was achieved simply by unplugging the grow light before recording. In LD, light intensities oscillated daily between 115 and 0 lux during the photophase and scotophase, respectively. In LD (16:8), temperature oscillated daily between 24 and 26 °C, while in DD temperature oscillated between 24 and 25 °C. Recordings were started at approximately zeitgeber time (ZT) and circadian time (CT; subjective time) 4 in LD and DD, respectively. The experimental timelines and metadata for each video replicate can be found in Supp. Table S1.

### Aphid Mortality and Escape Scoring

To determine adult aphid survival and the exact time of death or escape from the arena, the hour-long chunks from each video replicate were imported into the BORIS software (Friard & Gamba, 2016). Individual aphid mortality and escape were annotated by performing a reverse scan, inspecting the recording hour-by-hour starting from the last video chunk and working backward to identify the point of death or escape. Adults were considered dead if they remained motionless and appeared shriveled and desiccated. Mortality scoring was unable to be automated by quantifying activity levels alone due to the observation that nymphs can drag adult carcasses over long distances across the arena chamber. The resulting mortality records annotated with BORIS were exported as tab-separated value (TSV) files and integrated into the downstream Snakemake pipelines to truncate tracking trajectories at the time of death or escape. A log-rank test was used to determine differences in mortality between levels of light treatment, and survival curves were estimated using the Kaplan-Meier method (Kaplan & Meier, 1958; Rich et al., 2010). Aphids that escaped from their arena chamber or that were alive at the end of the 96-hour recording were treated as censored observations. To summarize survival, we calculated the restricted mean survival time (RMST) over the 96-hour recording, as well as survival probabilities at 48 and 96 hours. The 95% confidence intervals for survival probabilities were estimated using Greenwood’s formula (Greenwood, 1926).

### SLEAP Model Training and Video Tracking Pipeline

Automated pose estimation was conducted using custom, top-down U-Net models created with the SLEAP Python library (Pereira et al., 2022). A user-defined anatomical skeleton was made comprising nine keypoints: including the head, abdomen (centroid), cauda, and the tip of each tarsus. Although models were trained and inferenced across the video dataset using the full skeleton, the analyses in this study specifically focus on the position of the abdomen. Frames across the 96-hour recording were manually labelled using the SLEAP GUI to ensure models could perform accurately across a wide variety of aphid postures and behaviors, and in the presence of background clutter and occlusions introduced by honeydew deposition and the accumulation of nymphs. Overall, *n* = 3,574 instances of adult aphids were labelled across *n* = 614 unique frames. Of these frames, 90% and 10% were assigned for training and validation, respectively. Data augmentation was applied during training including random rotations between ±180°, scaling from 0.9 to 1.1×, and contrast adjustments between 0.5 and 2.0×. Models were trained with the NVIDIA GPU mentioned above with the parameters of 16 initial filters, a filter scale rate of 2, and a maximum stride of 4. Learning optimization was conducted using the Adam optimizer with an initial learning rate of 1 × 10^-4^, a batch size of 8, and online hard keypoint mining enabled. To increase inference speeds, final models were exported in TensorRT format with an inference batch size of 32. Overall, the model had accurate performance; in the validation dataset, the median distance between model predictions and the manually annotated ground truth position for the abdomen was 0.027 mm (IQR, 0.02–0.03) (Fig. 1A, B).

To scale inference across the large video dataset, an automated pipeline was developed using Snakemake. This pipeline allowed for local inference to be performed across all hour-long video chunks for each video replicate using the sleap-nn Python API and the exported TensorRT model. This pipeline was run with four Snakemake cores, enabling inference across four videos at a speed of approximately 60 FPS each, reaching a total batched inference speed of approximately 240 FPS. To maximize processing speed, identity tracking in SLEAP was omitted during inference, as this real-time tracking significantly decreased inference speed. Keypoint predictions were instead exported to tabular CSV files and further converted into compressed HDF5 files containing raw pose coordinates in each frame across every 1-hour video chunk. In a secondary Snakemake pipeline, individual identities were assigned based on spatial position, utilizing the fact that individuals remained isolated within defined coordinate regions corresponding to each chamber in the arena (Supp. Fig. S2). All chunk-level coordinate data across the 96-hour recording window were then synchronized with the mortality data by terminating each signal at the time of death, filtered for coordinate position and each aphid assigned an identity, and finally merged into a single Apache Parquet file per experiment for downstream analysis. All renders of SLEAP tracking data overlayed on video frames were generated using the render functions in the sleap-io Python API.

### Activity Analysis

To quantify locomotor activity from the SLEAP tracks stored in the Parquet files, we wrote custom Python scripts that computed the distance each aphid’s abdomen traveled across frames, summing the values into one-minute activity bins (i.e., 3,600 frames at 60 FPS; downsampled to 1,800 frames at 30 FPS). To eliminate tracking noise and ensure biological accuracy, a multi-tier filtering protocol was applied at both the frame-by-frame and minute-bin levels. First, the data were downsampled from the original recording framerate of 60 FPS to 30 FPS to reduce high frequency keypoint jitter. Additionally, the coordinate trajectories were smoothed with a 5-frame rolling median filter. Frame-to-frame distance was then calculated by finding the Euclidean distance between consecutive abdomen positions (in x, y coordinates) across frames. To prevent small micromovements and keypoint tracking errors from accumulating in each minute bin when summing the distance traveled across frames, we applied a minimum and maximum displacement filter between 3 and 50 pixels (px) per frame. After summing these distances into each bin, a minimum bout threshold of 76 px per minute (corresponding to the average adult body length) was applied. These filtered one-minute binned activity signals were used for the downstream activity and rhythmicity analysis.

Data from the one-minute activity bins were then preprocessed to convert raw pixel distances into centimeters with the scaling factor of 281 px/cm. To compare differences in activity between the photophase and the scotophase, which are different durations, distance travelled was converted to an hourly rate by dividing the distance by the total duration of each respective phase of day. Since recordings started at ∼ZT 4, the final 4 hours of recording that represented day 5 were omitted from the modelling dataset. To determine differences in activity rates between each phase of day and light treatment, the data were modelled using a generalized linear mixed model (GLMM) with a Tweedie distribution and a log-link function using the glmmTMB R package. An initial model was fit using the interaction of light treatment (LD/DD) and phase of day (photophase/scotophase or subjective photophase/scotophase). Since patterns of activity were shown to change across the recording window as aphids begin to settle into the arena or die, a second model was fit that included the day of recording (1–4) as an interaction. In each model, individual aphid identity was included as a random intercept as each phase of day and day of recording represents a repeated measure. Model assumptions were validated using the DHARMa R package. The emmeans R package was used to generate estimated marginal means (EMM) and compute pairwise comparisons with *p*-values corrected for multiple tests using Tukey’s honest significant difference method. All estimates and ratios are reported on the response scale.

### Rhythmicity Analysis

Rhythmicity analysis was conducted in Python utilizing Lomb-Scargle (LS) periodograms from the Time Series module in the Astropy library. Raw data was first linearly detrended by subtracting a first-degree polynomial from each aphid’s activity signal (Leise, 2017). The periodogram search window was limited to 20–28 hours. Only the activity signals of individuals who both remained in the arena and survived longer than 56 hours, representing two times the maximum search window period, were included in the analysis. The standard LS power normalization method was used and false alarm probabilities (FAP) at an α = 0.05 were calculated using the Baluev method. Significant periodogram peaks exceeding 1.25× the FAP threshold were identified using the find_peaks() function in the Signal module of the SciPy library. Maxima 1.25× greater than the FAP threshold that were on the boundaries of the search window were not considered significant peaks. Individuals were classified as having arrhythmic, simple, or complex activity rhythms. Arrhythmic individuals had no significant peak detected above the FAP within the target window, simple individuals had exactly one peak detected above the FAP in the target window, and complex individuals had >1 peak within the target window (Beer et al., 2017). It should be noted that having >1 peak does not indicate two separate rhythms but may reflect noisy signals or non-stationary rhythmicity. Differences in the peak period detected by LS across light treatments were compared using a Mann-Whitney *U* test. Differences between the proportions of rhythmic (simple and complex) and arrhythmic individuals across light treatments were tested using a Fisher’s exact test. Further, differences between the proportions of all rhythmicity classes across light treatments were tested using a Monte Carlo permutation χ^2^ test.

For each aphid determined to be rhythmic by LS, a single-order harmonic regression model was fit to the raw activity signal using the peak period detected by LS. These models were used to extract rhythmic parameters such as phase and amplitude and are represented by the equation:

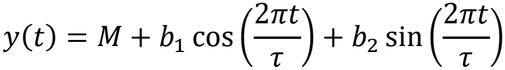

The parameters extracted from this model include the mesor (*M*; midline estimating statistic of rhythm), the amplitude defined as 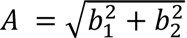, and the acrophase (i.e., time of the highest peak) which was calculated modulo-24 with the origin of ZT/CT 0 and defined as 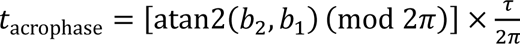. Amplitude and mesor parameters are reported on the cm/min scale, relative amplitude was additionally calculated by dividing the amplitude by the mesor. Differences in amplitude parameters between light treatments were determined using a Mann-Whitney *U* test. Because acrophase is a circular parameter wrapped modulo-24, tools that assume linear distances between values are unsuitable. As such, we employed Watson’s *U*^2^ test to determine differences in acrophase between light treatments and calculated the circular median and mean to visualize using polar plots. When a treatment group had an even number of aphids, a range of values tied for the circular median. In this case, the midpoint of this range was chosen.

### Data and Code Availability

The parquet files containing the raw abdomen coordinates and the CSV file containing the filtered activity bins that were used in the analysis can be found at the Zenodo repository: 10.5281/zenodo.22816162. The code for the entire activity and rhythmicity analysis can be found at the public GitHub repository: github.com/dankunk/Rpadi_Video_Tracking_Analysis. The Snakemake pipeline for inference and the accompanying SLEAP U-Net model in TensorRT format can be found at the public GitHub repository: github.com/dankunk/RpadiSleapInferencePipeline.

## Results

### *R. padi* Survives Longer in DD When Feeding on Artificial Diet

In total, *n* = 48 age-synchronized apterous *R. padi* adults were recorded over a 96-hour period in either LD or DD (*n* = 96 total individuals) (Fig. 1C). Three aphids escaped from the LD group during the first and second video replicates. Overall, aphids survived significantly longer in DD compared to their LD counterparts (log-rank test, *χ^2^* = 10.83, *p* = 1.00 × 10^-3^) (Fig. 1D). While survival probabilities at 48 hours were similar between the two treatments (LD: 80.6%, 95% CI: 69.2–92.0%; DD: 83.3%, 95% CI: 72.8–93.9%), they sharply decreased in LD thereafter. By the end of the 96-hour recording, the estimated survival probability in DD remained at 70.8% (95% CI: 58.0–83.7%), compared to just 34.7% (95% CI: 20.9–48.5%) in LD. Accordingly, the restricted mean survival time (RMST) over the 96-hour period was higher for aphids in DD (82.8 hours) than for those in LD (71.6 hours).

### *R. padi* Shows a Diurnal Pattern of Locomotor Activity

Locomotor activity was shown to be highly variable among individuals, with a variety of different distributions of activity being displayed across the 96-hour recording window. Overall, aphids appeared to be most active during the photophase with a lower proportion of individuals also displaying activity in the scotophase. Additionally, common patterns of activity can be seen across both light treatments; these include high bursts of activity followed by bouts of quiescence in addition to long periods of sustained, continuous activity (Fig. 2).

**Figure 2.**
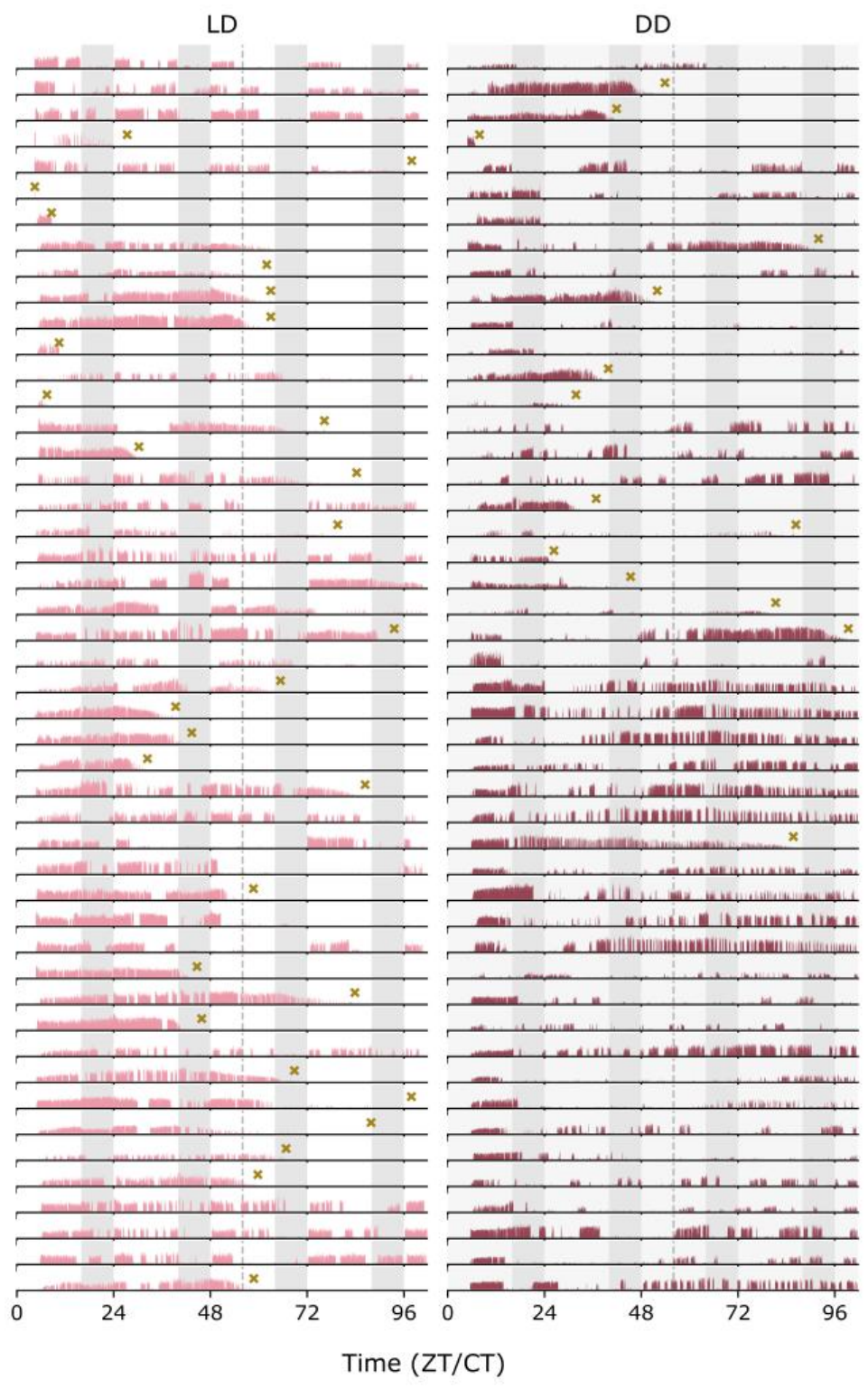
Individual locomotor activity profiles across the recording window under light-dark (LD) and constant darkness (DD) treatments. Continuous actograms displaying the locomotor activity of individual aphids maintained under LD (light red) or DD (dark red) treatments. Each row represents the activity of a single individual, arranged vertically by experimental video replicate and arena track (individuals 1–6 and videos 1–8, top to bottom). In these subplots, each vertical tick represents the activity in each minute bin (distance travelled, cm/min). The y-axes for each subplot share a fixed scale and are omitted for visual clarity. Alternating white and gray shading represents the photophase and scotophase in LD, while alternating light gray and dark gray shading represents the subjective photophase and scotophase in DD. Gold crosses indicate the time of death or escape while subplots lacking a gold cross represents individuals that survived across the full recording window. The vertical dashed gray line represents the 56-hour cutoff utilized for downstream rhythmicity analysis.

To determine whether there was a significant difference in the activity rate between the interaction of light treatment and phase of day, a Tweedie GLMM was fit to the data with the interaction of phase of day and light treatment (Table 1). In LD, the activity rate was significantly higher during the photophase at 1.83× the rate observed during the scotophase (*z* = 5.49, *p* = 2.45 × 10^-7^). In DD, the activity rate during the subjective photophase was 1.26× that of the subjective scotophase; however, this effect was not significant (*z* = 2.17, *p* = 0.13). When comparing within each phase of day, the subjective photophase activity rate in DD was significantly lower, at 0.52× the rate observed in the photophase in LD (*z* = -6.62, *p* = 2.09 × 10^-10^). Further, the subjective scotophase activity rate in DD was 0.75× that of the scotophase activity rate in LD; however, this effect was not significant (*z* = -2.37, *p* = 0.08).

**Table 1.** Estimated marginal means (EMM) of *R. padi* locomotor activity rate (cm/h) by light treatment and phase of day.

| **Recording day** | **Phase of day** | **LD** |  | **DD** |  |
|  |  | **EMM ± SE** | **95% CI** | **EMM ± SE** | **95% CI** |
|---|---|---|---|---|---|
| Days 1–4 (averaged) | Photophase | 146.61 ± 13.44 | 122.50–175.48 | 75.72 ± 6.92 | 63.30–90.57 |
|  | Scotophase | 79.91 ± 8.37 | 65.09–98.11 | 60.25 ± 6.07 | 49.46–73.40 |
| Day 1 | Photophase | 183.68 ± 23.10 | 143.56–235.01 | 121.33 ± 15.86 | 93.90–156.76 |
|  | Scotophase | 137.72 ± 21.24 | 101.79–186.32 | 72.87 ± 11.71 | 53.18–99.86 |
| Day 2 | Photophase | 179.73 ± 23.43 | 139.21–232.04 | 49.65 ± 7.22 | 37.33–66.03 |
|  | Scotophase | 87.07 ± 14.76 | 62.46–121.39 | 43.16 ± 7.68 | 30.45–61.17 |
| Day 3 | Photophase | 122.88 ± 17.91 | 92.34–163.52 | 58.03 ± 8.83 | 43.07–78.20 |
|  | Scotophase | 21.96 ± 4.87 | 14.22–33.92 | 59.59 ± 10.69 | 41.93–84.70 |
| Day 4 | Photophase | 76.10 ± 13.50 | 53.76–107.73 | 78.34 ± 11.76 | 58.37–105.14 |
|  | Scotophase | 24.16 ± 6.38 | 14.40–40.53 | 61.13 ± 11.26 | 42.61–87.69 |

Since the patterns of activity between the photophase and scotophase were seen to change over the recording window we fit an additional Tweedie GLMM including the day of recording as another interacting predictor variable. Following modelling, contrasts were conducted within each day of recording (Table 1). During the first day of recording, aphids in LD had an activity rate during the photophase that was 1.33× that of the scotophase, although this effect was not significant (*z* = 1.62, *p* = 0.37). For aphids in DD, the activity rate was significantly higher in the subjective photophase, at 1.66× that of the subjective scotophase (*z* = 2.72, *p* = 0.03). During the photophase/subjective photophase, aphids in LD had a significantly higher activity rate, at 1.51× that of their DD counterparts (*z* = 2.61, *p* = 0.04). Further, during the scotophase/subjective scotophase, aphids in LD also had a significantly higher activity rate, at 1.89× that of their DD counterparts (*z* = 3.10, *p* = 0.01) (Fig. 3A).

**Figure 3.**
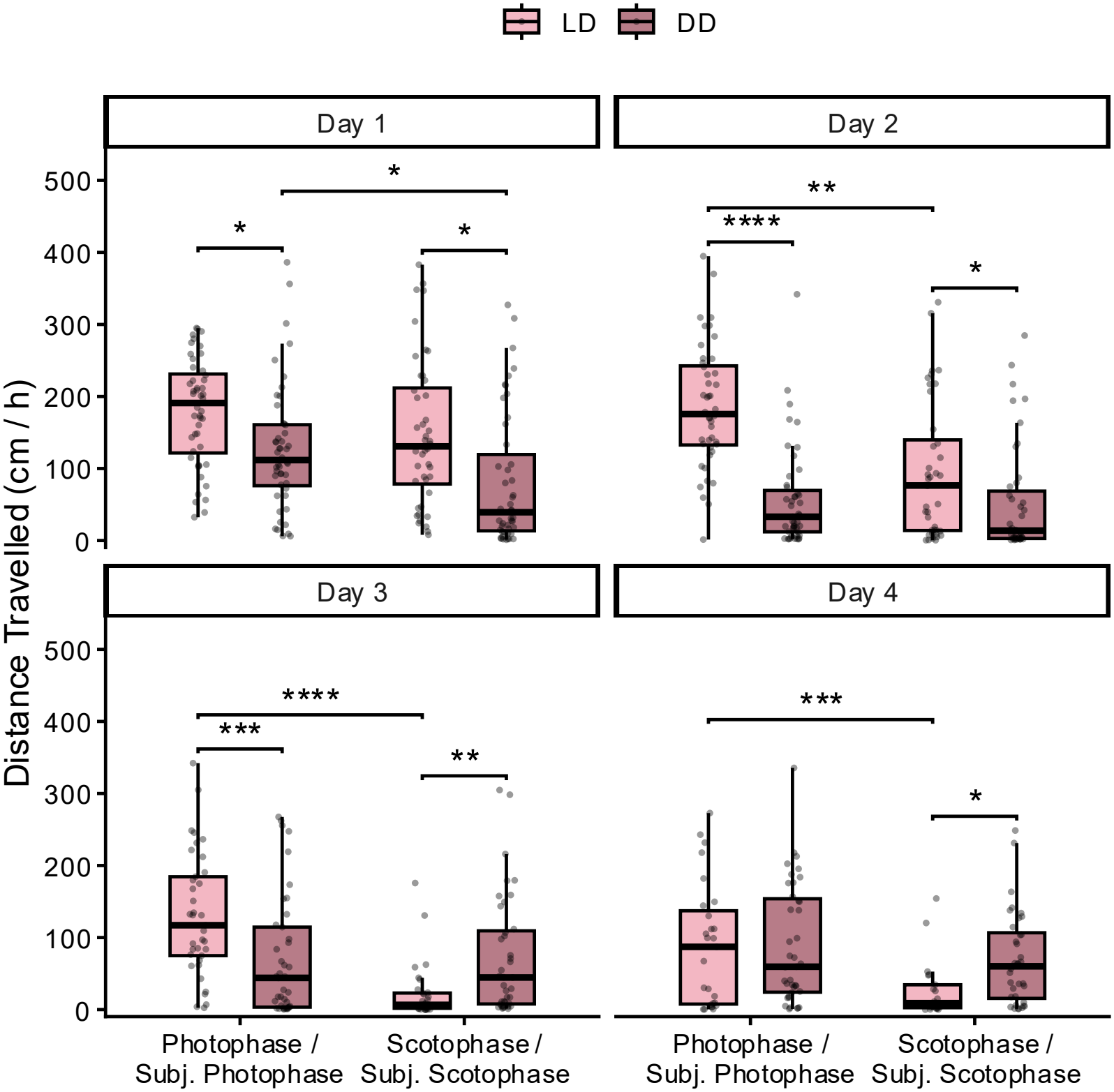
Hourly locomotor activity rates of *R. padi* across phase of the day (photophase/subjective photophase and scotophase/subjective scotophase) over each day of the recording window. Boxplots display the hourly activity rate (cm/h) of adults maintained under light-dark (LD, light red) or constant darkness (DD, dark red) across days 1–4 of recording. Activity was calculated by summing the filtered distance travelled in each one-minute bin of activity (cm) over each phase of day and normalizing by each respective duration in hours (i.e., cm/h). Boxes indicate the observed median and interquartile range (IQR), whiskers indicate the minimum and maximum within 1.5× the IQR, and points in gray represent the activity rates for each individual. Pairwise contrasts between phase of day within each light treatment and between light treatments within each phase of day, were generated from a Tweedie generalized linear mixed model (GLMM) with *p*-values adjusted using Tukey’s method (* *p* < 0.05, ** *p* < 0.01, *** *p* < 0.001, **** *p* < 0.0001).

On the second day of recording, aphids in LD had a significantly higher activity rate during the photophase that was 2.06× that of the scotophase (*z* = 3.74, *p* = 1.04 × 10^-3^). In DD, aphids had an activity rate during the subjective photophase that was only 1.15× that of the subjective scotophase; this difference was not statistically significant (*z* = 0.67, *p* = 0.91). Further, during the photophase/subjective photophase, aphids in LD had a significantly higher activity rate compared to their DD counterparts, at 3.62× the rate in DD (*z* = 7.38, *p* = 9.63 × 10^-13^). During the scotophase/subjective scotophase, aphids in LD had a significantly higher activity rate, at 2.02× that of aphids in DD (*z* = 3.07, *p* = 0.01) (Table 1, Fig. 3B).

On the third day of recording, aphids in LD had a significantly higher activity rate during the photophase that was 5.59× that of the scotophase (*z* = 6.96, *p* = 1.99 × 10^-11^). In DD, aphid activity during the subjective photophase was 0.97× that of the subjective scotophase, which was not statistically significant (*z* = -0.12, *p* = 1.00). During the photophase/subjective photophase, aphids in LD had a significantly higher activity rate at 2.12× that of aphids in DD (*z* = 3.93, *p* = 4.93 × 10^-4^). During the scotophase/subjective scotophase, aphids in LD had a significantly lower activity rate, at 0.37× that of their DD counterparts (*z* = -3.68, *p* = 1.35 × 10^-3^) (Table 1, Fig. 3C).

On the final full day of recording, aphids in LD had a significantly higher activity rate during the photophase, 3.15× that of the scotophase (*z* = 3.85, *p* = 6.81 × 10^-4^). In DD, the activity rate during the subjective photophase was 1.28× that of the subjective scotophase; however, this effect was not significant (*z* = 1.14, *p* = 0.66). During the photophase/subjective photophase, the activity rate in LD was 0.97× that of DD, which was not a significant effect (*z* = -0.14, *p* = 1.00). However, during the scotophase/subjective scotophase, aphids in LD had a significantly lower activity rate at 0.40× that of their DD counterparts (*z* = -3.00, *p* = 0.01) (Table 1, Fig. 3D).

### Periodogram Analysis of *R. padi* Activity Reveals Rhythmicity in Both LD and DD

To understand how the activity of *R. padi* changes continuously over time and whether rhythmic variation occurs with a period of approximately 24 hours, we first filtered our dataset to only contain individuals that were both alive and present in the arena past 56 hours of recording. In LD and DD, *n* = 34 and *n* = 39 aphids were utilized for rhythmicity analysis, respectively. Overall, the majority of aphids in both light treatments had a single peak within the periodogram search window of 20–28 hours that was above the FAP. In LD and DD, the number of aphids regarded as having a simple rhythm within the search window was 24 (70.59%) and 29 (74.36%) individuals, respectively. Further, no individuals were determined to have a complex rhythm in LD while 5 (12.82%) individuals in DD were found to have a complex rhythm. The remaining 10 (29.41%) and 5 (12.82%) individuals in LD and DD were found to be arrhythmic with no peak found in the search window, respectively (Fig. 4A). Out of all the arrhythmic individuals in both light treatments, the peak power fell at the boundary of the search window suggesting the true peak periodicity lies somewhere beyond the search window boundaries. When comparing the overall proportion of rhythmic (simple and complex) to arrhythmic individuals between light treatments, the difference was not statistically significant (Fisher’s exact test, odds ratio = 0.35, *p* = 0.09). However, when comparing across the proportion of all three rhythmicity classes (simple, complex, and arrhythmic) there was a significant difference between light treatments (Monte Carlo χ^2^ test, 5,000 permutations, χ^2^ = 6.83, *p* = 0.03). Further, the median peak period detected by LS for aphids in LD was 23.10 hours (IQR, 22.09–23.94) compared with 23.66 hours in DD (IQR, 22.17–25.04), a difference that was not statistically significant (Mann-Whitney *U* test, *U* = 341.50, *p* = 0.30) (Fig. 4B).

**Figure 4.**
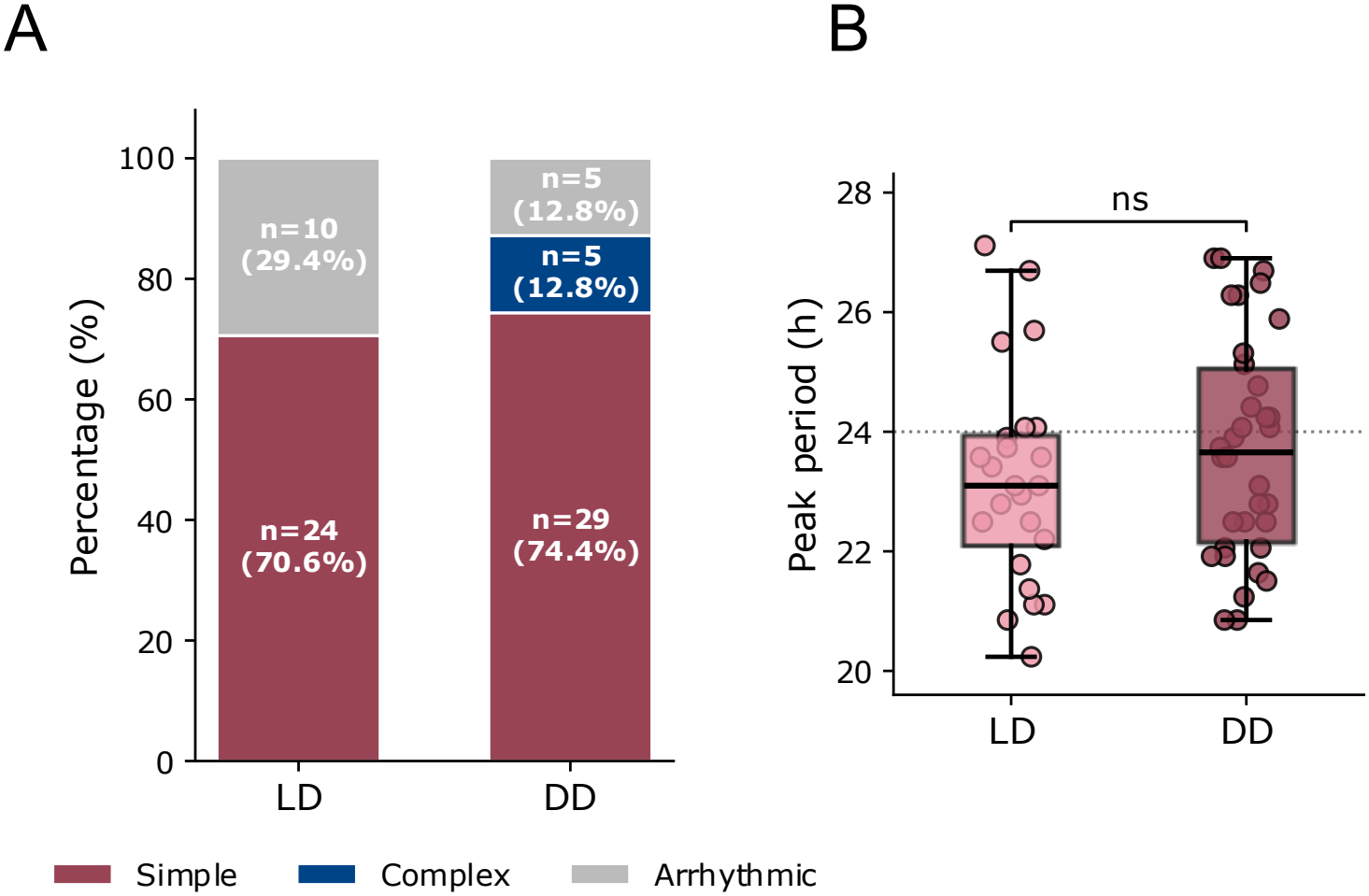
Periodicity classification and peak period estimation of *R. padi* locomotor activity signals under light-dark (LD) and constant darkness (DD). Periodicity analysis was performed on individuals who remained in their respective chamber and were still surviving past 56 hours into the recording window (LD, *n =* 34; DD, *n* = 39). **(A)** Stacked bar plot showing the proportion of individuals categorized into each rhythmicity class based on the Lomb-Scargle (LS) periodograms evaluated within a search window of 20-28 h (*α* = 0.05 false alarm probability (FAP) threshold): simple rhythm (one peak above the FAP within the search window; dark red), complex (>1 peak above the FAP within the search window; dark blue), and arrhythmic (no peak exceeding the FAP within the search window; gray). Numbers and percentages on bars denote the sample counts and proportions within each light treatment. (**B**) Boxplots displaying the distribution of detected LS peak periods (h) for rhythmic aphids under LD (*n* = 24, light red) and DD (*n* = 34, dark red). Boxes represent the median and interquartile range (IQR), whiskers represent the maximum and minimum values within 1.5× the IQR, and colored points represent the individual peak periods detected. The significance bracket denotes the results of a Mann-Whitney *U* test conducted comparing peak periods between light treatments (*p* = 0.30).

### Rhythmicity Parameters Differ between Light Treatments

To quantify differences in rhythmicity parameters between light treatments, a single-order harmonic regression model was fit to each aphid’s activity signal at the peak period identified by LS. In LD, the acrophase (i.e., time of peak activity; calculated in circular space) was significantly earlier in the day as compared to DD, with a circular median acrophase of ZT 7.16 (IQR, 2.13–9.02) compared to CT 11.65 (IQR, 9.43–13.98), respectively (circular means, ZT 7.26 and CT 11.77; Watson’s *U^2^* test, *U^2^* = 0.38, *p* = 1.0 × 10^-3^) (Fig. 5A). Since both groups had an even number of rhythmic aphids, each circular median is the midpoint of the range between the two middle values (LD, ZT 7.03–7.29; DD, CT 11.16–12.14). The amplitude of each rhythm was higher in LD as compared to DD, with a median of 0.86 cm/min (IQR, 0.48–1.14) and 0.58 cm/min (IQR, 0.38–0.82); however, this effect was not statistically significant (Mann-Whitney *U* test, *U* = 526, *p* = 0.06) (Fig. 5B). The mesor (i.e., the midpoint of the rhythm) was significantly higher in LD than in DD, with median values of 1.75 cm/min (IQR, 1.38–2.48) and 0.86 cm/min (IQR, 0.50–2.02), respectively (Mann-Whitney *U* test, *U* = 608, *p* = 1.64 × 10^-3^) (Fig. 5C). Interestingly, comparing the relative amplitude between light treatments, which normalizes the amplitude by the mesor, aphids in LD had a significantly lower relative amplitude as compared to their DD counterparts, with medians of 0.46 (IQR, 0.32–0.60) and 0.57 (IQR, 0.41–0.95), respectively (Mann-Whitney *U* test, *U* = 263, *p* = 0.02) (Fig. 5D).

**Figure 5.**
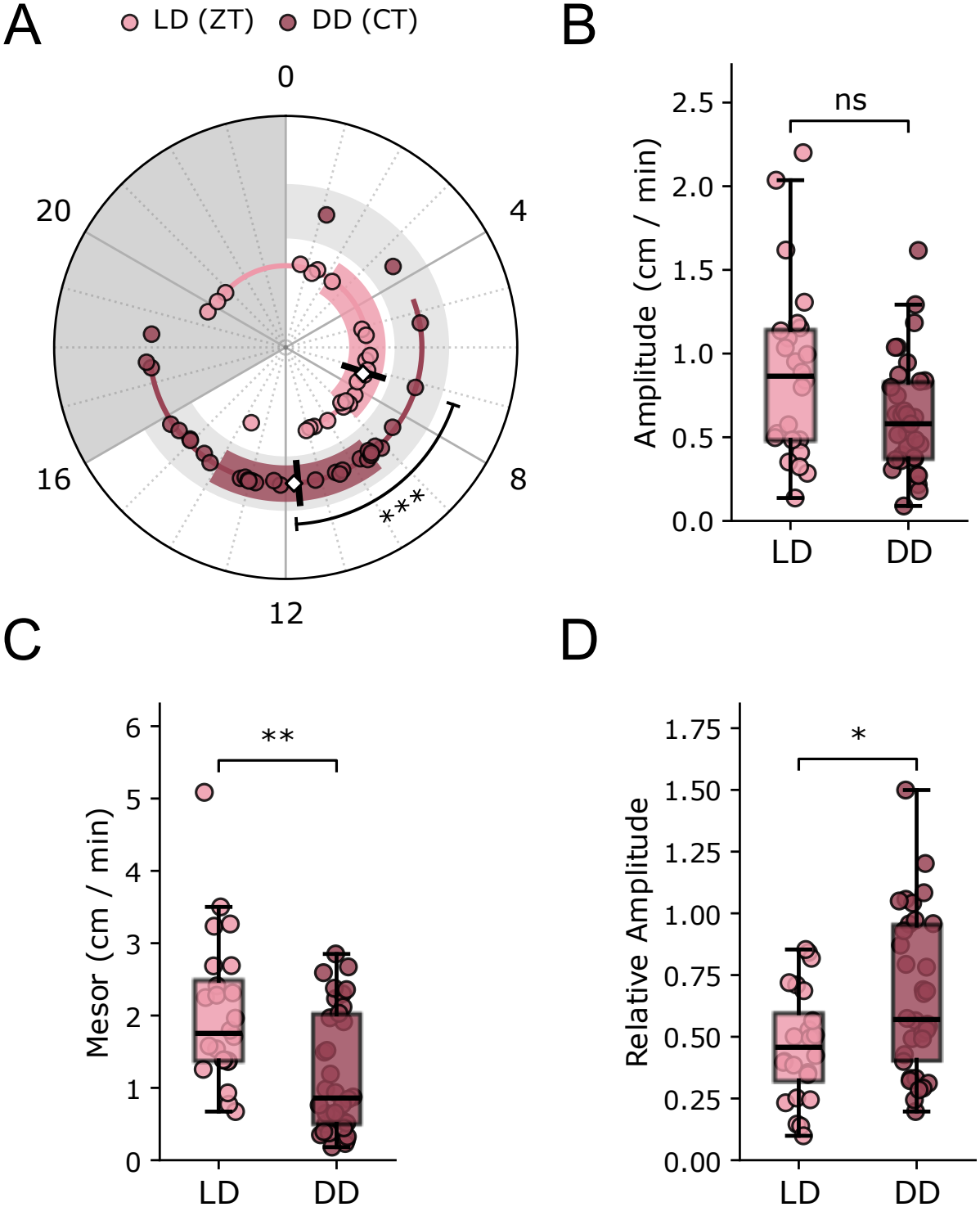
Rhythmicity parameters extracted from harmonic regression of *R. padi* locomotor activity signals under light-dark (LD) and constant darkness (DD). Parameters were derived by fitting single-order harmonic regression models to each aphid’s activity signal using the peak period identified by Lomb-Scargle periodograms (LD, *n* = 24; DD, *n* = 34). (**A**) Polar boxplot displaying the acrophase distributions in LD (zeitgeber time, ZT; light red) and DD (circadian time, CT; dark red) modulo-24 hours. Curved boxes represent the circular median and circular interquartile range (IQR; 25th to 75th percentiles determined by re-centering the data modulo-24 around the median). The black line indicates the circular median, taken as the midpoint of the range of tied values because each group had an even number of aphids. The curved whiskers extend to the 5^th^ and 95^th^ percentile, the white diamond indicates the circular mean, and the colored points represent the individual acrophases. White and gray shading indicates the photophase and scotophase, respectively. For DD, light and dark gray shading indicates the subjective photophase and subjective scotophase, respectively. The curved significance bracket indicates the results from a Watson’s circular *U^2^* test (*p* = 1.0 × 10^-3^). (**B-D**) Boxplots comparing rhythmicity parameters between LD (light red) and DD (dark red). Boxes indicate the median and interquartile range (IQR), whiskers represent the minimum and maximum values within 1.5× the IQR, and colored points represent each aphid’s individual value. Statistical brackets represent the results from Mann-Whitney *U* tests. The plots display the (**B**) amplitude (cm/min; *p* =0.06), (**C**) mesor (cm/min; *p* = 1.64 × 10^-3^), and (**D**) relative amplitude (*p* = 0.02) derived from the harmonic regression model.

## Discussion

Previous chronobiological studies of aphid locomotor activity have relied on infrared beam-break systems; however, aphids are largely sessile insects that additionally give birth to motile nymphs, making these tools less reliable for tracking the activity of individuals. To overcome these limitations, we used a combination of computational tools and techniques to track individual adult aphids across long duration videos in both LD and DD treatments. We found that when feeding on artificial diets, *R. padi* exhibits diurnal, 24-hour rhythms in locomotor activity in the presence of light-dark cycles that persist, more subtly, under constant darkness.

Visualizing individual locomotor activity with actograms revealed inter-individual variability; however, there were common motifs of activity apparent in both LD and DD. One of these frequently observed patterns was intermittent bursts of movement followed by bouts of quiescence, possibly indicating cyclic transitions from locomotion to feeding on the diet. A separate pattern consisted of long durations of activity followed by little to no activity, suggesting aphids engage in longer bouts of feeding after expending energy to locate a suitable feeding site. Moreover, some of these long bouts of activity were followed shortly by death, further suggesting that this heightened activity may be related to a starvation and foraging response. These common activity motifs likely have key behavioral and physiological foundations, possibly related to gustatory cue processing and host selection, that warrant future investigation.

Despite the variation in activity across individuals, a diurnal pattern of activity was present in LD, with the EMM activity rate in the photophase exceeding that of the scotophase across all days of recording. In DD, although the EMM subjective photophase rate was elevated compared to the subjective scotophase for the first day of recording, these population-level diurnal patterns were not detectable on any days following. Further, aphids in LD were generally more active during the photophase than their DD counterparts. The heightened activity and diurnal variation in LD could simply be explained by the general stimulating effect of light and temperature cycles, essentially masking the true endogenous nature of aphid locomotor activity (Mrosovsky, 1999; Bittman, 2020). While, temperature showed variation in DD, it was to a lesser extent than in LD due to the ambient heat generated from the visible LED light. In addition to these masking effects in LD, since diet sachets were not refreshed throughout the recording window to not disturb the aphids, this trend of higher activity could also be explained by an increased degradation of light-sensitive diet ingredients in LD as compared to DD, leading to greater malnourishment. States of starvation and heightened locomotor and feeding activity have been previously correlated across numerous insects, including in aphids (Yu et al., 2016; Chung et al., 2017; Li et al., 2018; Peng et al., 2021; Baz et al., 2025; Huygens et al., 2025). Experimental constraints regarding the light-sensitive nature of artificial diet and the simplistic construction of diet sachets limit our ability to tease apart these possible explanatory factors. Legacy experiments that used diet sachets fed by syringes could possibly be adapted to stream fresh diet to aphids at regular intervals without having to physically move them from their feeding location (Tjallingii, 1995); however, these syringe-fed diet sachets would themselves introduce additional sources of stimuli.

Across the 96-hour window, the locomotor activity of individual aphids, most notably in LD, tended to progressively drop. This dampening of activity could be explained by aphids settling into the diet to feed for longer bouts, or by physiological decline as certain individuals begin to weaken and die. Since aphids were not pre-entrained on artificial diet before the start of the video recordings, this dampening could possibly be explained by aphids losing zeitgebers emanating from the plant over the course of the recording window, with fewer rhythmic metabolic and gustatory inputs causing the overall strength of endogenously driven rhythms to decrease over time. Food cues have been shown to be strong zeitgebers for mammals and insects such as honeybees (Damiola et al., 2000; Jain & Brockmann, 2018; Beer & Helfrich-Förster, 2020). Aphids, due to their unique lifestyle, may differ from *Drosophila* and other insects where light is typically thought to be the primary zeitgeber (Oishi et al., 2004; Singh, Potdar & Sheeba, 2022). Utilizing longer recording windows that track the activity of each aphid up to the point of death and recording aphids on both diets and host plants would allow these dynamics to be understood in greater detail.

Comparing population-level activity between the photophase and scotophase revealed strong diurnal patterns of activity in LD that were seemingly attenuated in DD; however, rhythmicity modeling at the level of the individual detected significant rhythms in the activity signals of the majority of aphids in both light treatments. Specifically, the activity signals in both LD and DD had median periods close to 24 hours as detected by Lomb-Scargle periodograms. The trend of a higher proportions of rhythmic individuals in DD was not expected and may be partly explained by the greater mortality of aphids in LD, as aphids that died before the end of the recording had shorter activity signals, giving LS less data to detect a 24-hour rhythm. Because the LS false alarm probabilities assume uncorrelated noise, as discussed below, the proportions of rhythmic individuals in both light treatments may be inflated and should be interpreted with caution. Additionally, the median period of aphids in DD was slightly below 24 hours, while it would be expected to be slightly above 24 hours for diurnal animals by Aschoff’s first rule (Beaulé, 2009). The non-significant difference in periods between aphids in LD and DD may also suggest that aphids are still in a transitional rather than a truly free running state, as aphids were transferred directly to DD without prior dark entrainment. Previous literature has shown *A. pisum* to have activity rhythms that persist in DD on artificial diet; however, the authors did not report any statistics on the specific periods detected in each light treatment (Beer et al., 2017).

The acrophase statistics generated from our harmonic regression models provide additional evidence that aphids are diurnally active animals, with peak activity in LD occurring near the middle of the day at approximately ZT 7. Interestingly, in DD there was a significant acrophase shift later into the subjective photophase, with peak activity occurring at approximately CT 12. While this shift could indicate that aphids in DD are starting to drift out of phase compared to those in LD, as would be expected for aphids deprived of zeitgebers that may be beginning to enter a free-running state, drift alone seems unlikely to explain a shift of this size during the relatively small recording window. Instead, the masking effects of light and temperature cycles, as discussed above, may shift peak activity earlier in the day in LD. Longer recordings or experiments using light pulses could help to distinguish between these possibilities. The additional parameters from our harmonic regression analysis further confirm the trend of higher activity in LD, with the mesor of activity rhythms being greater for aphids in LD than DD. Interestingly, the more subtle difference in amplitude between the two treatments and the higher relative amplitude in DD may indicate that the proportional strength of the activity rhythm was higher in DD, despite the lower overall activity that was observed. However, these trends should be interpreted with caution.

While the current study provides a better understanding of aphid locomotor rhythms, the analyses used have known limitations that require caution when interpreting their results. First, LS periodograms utilize relatively simplistic mechanisms for determining periodicity by assuming the signal can be explained by a combination of sinusoids. For complex waveshapes, such as the ones in our analysis, this can be problematic. Further, LS periodograms can have high spectral power outside of the search window even for periods that are irrelevant given the duration of the recording window, such as those greater than 48 hours. For example, if an aphid has high activity during the first two days of recording but low activity on the second two days, LS will try to fit a sinusoid with a period of approximately or greater than 48 hours, even though some of these periods would be more than half the recording window, meaning those rhythms could never be resolved in our signals. These strong peaks outside of the search window can lead to power spectra that have signals above the FAP, which is why we specifically searched for true peaks and excluded any maxima lying on the boundaries of the search window. Further, the false-alarm methods utilized in LS assume uncorrelated white noise, while biological signals are often autocorrelated, leading to high false positive rates. Single-order harmonic regression models have similar assumptions and drawbacks, mainly that signals are assumed to be sinusoids that have a constant amplitude across the recording. Implementing alternative computational techniques, such as wavelet analysis, harmonic regression models with damping terms, or LS FAP methods that can handle red noise represent a clear next step for analyzing these noisy and dynamic activity datasets (Leise, 2013; de Los Santos et al., 2020; Ejaz, Dodson-Robinson & Haley, 2026).

Beyond resolving adult locomotion, this experimental framework establishes a foundation for automated, long-duration phenotyping of additional aphid behaviors. The high-resolution videos acquired in our experiments can capture not only locomotor activity but also behaviors such as honeydew droplet excretion and nymphiposition. Analyzing the temporal dynamics of these behaviors using videos greatly improves upon the resolution limitations of manual counts, which often aggregate observations to 2- to 4-hour windows. Additionally, honeydew droplets frequently accumulate on top of one another obfuscating their true count, and small nymphs can often escape during these windows, while video recordings allow each behavior to be resolved at the exact moment of occurrence. Unlike locomotion, which can be reliably automated by tracking the position of the abdomen over time, excretion and nymphiposition involve more rapid, localized movements, such as abdominal shaking and cauda elevation. While previous groups have used global motion-detection methods to detect these behaviors, these algorithms remain sensitive to non-target background motion (Song et al., 2025). Manually annotating each excretion and nymphiposition event using dedicated software such as BORIS to build ground truth datasets represents the most impactful next step (Friard & Gamba, 2016). These annotations can then serve as benchmarks to test different automated frameworks, such as stereotyped posture-based behavioral segmentation tools (Berman et al., 2014; Weinreb et al., 2024; McKenzie-Smith et al., 2025). Because the efficacy of posture-based segmentation relies on the assumption that target behaviors exhibit distinct, stereotyped poses, additional supervised computer-vision deep learning models could be trained directly on video frames where the behavior of interest takes place. Although automated classification is challenged by the duration and sparseness of these events, they remain readily identifiable to human observers.

The video acquisition and keypoint detection pipeline used in this study can be further adapted across longer recording windows, whether by studying aphids that are more amenable to artificial diet or by expanding the arenas to house aphids on live host plants (Dorman et al., 2026). By pairing multi-behavioral phenotyping across extended durations with novel experimental treatments, such as varying photoperiods, light pulses, or RNAi knockdowns of target genes, this video tracking pipeline provides a powerful platform to better dissect the molecular mechanisms that govern aphid behavior. Having an increased understanding of aphid behavior, and the underlying regulatory pathways, will help to lead the development of informed management strategies that are more effective, efficient, and sustainable.

## References

Auclair JL. 1965. Feeding and nutrition of the pea aphid, *Acyrthosiphon pisum* (Homoptera: Aphidae), on chemically defined diets of various pH and nutrient levels. Annals of the Entomological Society of America 58:855–875. DOI: 10.1093/aesa/58.6.855.

Barberà M, Collantes-Alegre JM, Martínez-Torres D. 2017. Characterisation, analysis of expression and localisation of circadian clock genes from the perspective of photoperiodism in the aphid *Acyrthosiphon pisum*. Insect Biochemistry and Molecular Biology 83:54–67. DOI: 10.1016/j.ibmb.2017.02.006.

de Barros Dantas LL, Eldridge BM, Dorling J, Dekeya R, Lynch DA, Dodd AN. 2023. Circadian regulation of metabolism across photosynthetic organisms. The Plant Journal 116:650–668. DOI: 10.1111/tpj.16405.

Baz ES, Huygens C, Calevro F, Callaerts P. 2025. Analysis of the impact of extrinsic and intrinsic factors on aphid locomotion using a novel machine-learning based system to track insect behavior. Entomologia Generalis 45:381–389. DOI: 10.1127/entomologia/2025/2876.

Beaulé C. 2009. Aschoff’s rules. In: Binder M, Hirokawa N, Windhorst U eds. Encyclopedia of Neuroscience. Springer, Berlin, Heidelberg, 190–193. DOI: 10.1007/978-3-540-29678-2_383.

Beer K, Helfrich-Förster C. 2020. Model and non-model insects in chronobiology. Frontiers in Behavioral Neuroscience 14:601676. DOI: 10.3389/fnbeh.2020.601676.

Beer K, Joschinski J, Arrazola Sastre A, Krauss J, Helfrich-Förster C. 2017. A damping circadian clock drives weak oscillations in metabolism and locomotor activity of aphids (*Acyrthosiphon pisum*). Scientific Reports 7:14906. DOI: 10.1038/s41598-017-15014-3.

Berman GJ, Choi DM, Bialek W, Shaevitz JW. 2014. Mapping the stereotyped behaviour of freely moving fruit flies. Journal of the Royal Society Interface 11:20140672. DOI: 10.1098/rsif.2014.0672.

Bittman EL. 2020. Entrainment is NOT synchronization: An important distinction and its implications. Journal of Biological Rhythms 36:196. DOI: 10.1177/0748730420972817.

Buckley CR, Li X, Martí MC, Haydon MJ. 2023. A bittersweet symphony: Metabolic signals in the circadian system. Current Opinion in Plant Biology 73:102333. DOI: 10.1016/j.pbi.2022.102333.

Butt GR, Qayyum ZA, Jones MA. 2020. Plant defence mechanisms are modulated by the circadian system. Biology 9:454. DOI: 10.3390/biology9120454.

Chung BY, Ro J, Hutter SA, Miller KM, Guduguntla LS, Kondo S, Pletcher SD. 2017. *Drosophila* neuropeptide F signaling independently regulates feeding and sleep-wake behavior. Cell Reports 19. DOI: 10.1016/j.celrep.2017.05.085.

Colizzi FS, Beer K, Cuti P, Deppisch P, Martínez Torres D, Yoshii T, Helfrich-Förster C. 2021. Antibodies against the clock proteins Period and Cryptochrome reveal the neuronal organization of the circadian clock in the pea aphid. Frontiers in Physiology 12:705048. DOI: 10.3389/fphys.2021.705048.

Colizzi FS, Martínez-Torres D, Helfrich-Förster C. 2023. The circadian and photoperiodic clock of the pea aphid. Journal of Comparative Physiology A 210:627–639. DOI: 10.1007/s00359-023-01660-8.

Cortés T, Ortiz-Rivas B, Martínez-Torres D. 2010. Identification and characterization of circadian clock genes in the pea aphid *Acyrthosiphon pisum*. Insect Molecular Biology 19:123–139. DOI: 10.1111/j.1365-2583.2009.00931.x.

Damiola F, Le Minli N, Preitner N, Kornmann B, Fleury-Olela F, Schibler U. 2000. Restricted feeding uncouples circadian oscillators in peripheral tissues from the central pacemaker in the suprachiasmatic nucleus. Genes & Development 14:2950–2961. DOI: 10.1101/gad.183500.

Dedryver CA, Le Ralec A, Fabre F. 2010. The conflicting relationships between aphids and men: A review of aphid damage and control strategies. Comptes Rendus Biologies 333:539–553. DOI: 10.1016/j.crvi.2010.03.009.

Dorman SJ, Rivedal HM, Cruse C, Temple TN, Herb DW, Starchvick RJ, Anderson NP. 2026. Automated video tracking to phenotype plant resistance to aphid-transmitted yellow dwarf viruses in grass seed crops. Phytopathology. DOI: 10.1094/phyto-12-25-0378-r.

Douglas AE. 2003. The nutritional physiology of aphids. Advances in Insect Physiology 31. DOI: 10.1016/s0065-2806(03)31002-1.

Douglas AE. 2006. Phloem-sap feeding by animals: Problems and solutions. Journal of Experimental Botany 57:747–754. DOI: 10.1093/jxb/erj067.

Eisenbach J, Mittler TE. 1980. An aphid circadian rhythm: Factors affecting the release of sex pheromone by oviparae of the greenbug, *Schizaphis graminum*. Journal of Insect Physiology 26:511–515. DOI: 10.1016/0022-1910(80)90125-0.

Ejaz A, Dodson-Robinson S, Haley C. 2026. Red noise–based false alarm thresholds for astrophysical periodograms via Whittle’s approximation to the likelihood. The Astronomical Journal 171:124. DOI: 10.3847/1538-3881/ae2fe4.

Farré EM, Weise SE. 2012. The interactions between the circadian clock and primary metabolism. Current Opinion in Plant Biology 15:293–300. DOI: 10.1016/j.pbi.2012.01.013.

Friard O, Gamba M. 2016. BORIS: A free, versatile open-source event-logging software for video/audio coding and live observations. Methods in Ecology and Evolution 7:1325–1330. DOI: 10.1111/2041-210x.12584.

Greenwood M. 1926. A report on the natural duration of cancer. In: Reports on Public Health and Medical Subjects. HMSO, London.

Haydon MJ, Bell LJ, Webb AAR. 2011. Interactions between plant circadian clocks and solute transport. Journal of Experimental Botany 62:2333–2348. DOI: 10.1093/jxb/err040.

Helfrich-Förster C. 2019. Light input pathways to the circadian clock of insects with an emphasis on the fruit fly *Drosophila melanogaster*. Journal of Comparative Physiology A 206:259–272. DOI: 10.1007/s00359-019-01379-5.

Hodgson CJ, Lane IR. 1981. Some effects of photoperiod on larviposition and fresh weight- gain in *Myzus persicae*. Physiological Entomology 6:21–25. DOI: 10.1111/j.1365-3032.1981.tb00256.x.

Huygens C, Lopes MR, Baz ES, Vanden Broeck J, Calevro F, Callaerts P. 2025. NPF signaling-dependent maintenance of metabolic homeostasis in the pea aphid is mediated by a highly selective ligand-receptor interaction and tissue-specific changes in NPF and NPFR. Heliyon 11:e43504. DOI: 10.1016/j.heliyon.2025.e43504.

Jain R, Brockmann A. 2018. Time-restricted foraging under natural light/dark condition shifts the molecular clock in the honey bee, *Apis mellifera*. Chronobiology International 35:1723–1734. DOI: 10.1080/07420528.2018.1509867.

Joschinski J, Beer K, Helfrich-Förster C, Krauss J. 2016. Pea aphids (Hemiptera: Aphididae) have diurnal rhythms when raised independently of a host plant. Journal of Insect Science 16:31. DOI: 10.1093/jisesa/iew013.

Kaplan EL, Meier P. 1958. Nonparametric estimation from incomplete observations. Journal of the American Statistical Association 53:457. DOI: 10.2307/2281868.

Kloth KJ, ten Broeke CJM, Thoen MPM, Hanhart-van den Brink M, Wiegers GL, Krips OE, Noldus LPJJ, Dicke M, Jongsma MA. 2015. High-throughput phenotyping of plant resistance to aphids by automated video tracking. Plant Methods 11:4. DOI: 10.1186/s13007-015-0044-z.

Leise TL. 2013. Wavelet analysis of circadian and ultradian behavioral rhythms. Journal of Circadian Rhythms 11:5. DOI: 10.1186/1740-3391-11-5.

Leise TL. 2017. Analysis of nonstationary time series for biological rhythms research. Journal of Biological Rhythms 32:187–194. DOI: 10.1177/0748730417709105.

Li X, Qu MJ, Zhang Y, Li JW, Liu TX. 2018. Expression of neuropeptide F gene and its regulation of feeding behavior in the pea aphid, *Acyrthosiphon pisum*. Frontiers in Physiology 9:87. DOI: 10.3389/fphys.2018.00087.

de Los Santos H, Collins EJ, Mann C, Sagan AW, Jankowski MS, Bennett KP, Hurley JM. 2020. ECHO: An application for detection and analysis of oscillators identifies metabolic regulation on genome-wide circadian output. Bioinformatics 36. DOI: 10.1093/bioinformatics/btz617.

Marcovitch S. 1924. The migration of the Aphididae and the appearance of the sexual forms as affected by the relative length of daily light exposure. Journal of Agricultural Research 27:513–522.

Matsuda N. 2023. Hatching rhythm and clock gene expression in the egg of the pea aphid, *Acyrthosiphon pisum*. Journal of Insect Physiology 145:104489. DOI: 10.1016/j.jinsphys.2023.104489.

McKenzie-Smith GC, Wolf SW, Ayroles JF, Shaevitz JW. 2025. Capturing continuous, long timescale behavioral changes in *Drosophila melanogaster* postural data. PLOS Computational Biology 21:e1012753. DOI: 10.1371/journal.pcbi.1012753.

Mrosovsky N. 1999. Masking: History, definitions, and measurement. Chronobiology International 16:415–429. DOI: 10.3109/07420529908998717.

Ogawa K, Miura T. 2014. Aphid polyphenisms: Trans-generational developmental regulation through viviparity. Frontiers in Physiology 5:1. DOI: 10.3389/fphys.2014.00001.

Oishi K, Shiota M, Sakamoto K, Kasamatsu M, Ishida N. 2004. Feeding is not a more potent Zeitgeber than the light-dark cycle in *Drosophila*. Neuroreport 15:739–743. DOI: 10.1097/00001756-200403220-00034.

Peng X, Chen C, Huang Y, Wang S, Su S, Chen M. 2021. Expression patterns and functional analysis of the short neuropeptide F and NPF receptor genes in *Rhopalosiphum padi*. Insect Science 28:952–964. DOI: 10.1111/1744-7917.12842.

Pereira TD, Aldarondo DE, Willmore L, Kislin M, Wang SSH, Murthy M, Shaevitz JW. 2018. Fast animal pose estimation using deep neural networks. Nature Methods 16:117. DOI: 10.1038/s41592-018-0234-5.

Pereira TD, Tabris N, Matsliah A, Turner DM, Li J, Ravindranath S, Papadoyannis ES, Normand E, Deutsch DS, Wang ZY, McKenzie-Smith GC, Mitelut CC, Castro MD, D’Uva J, Kislin M, Sanes DH, Kocher SD, Wang SSH, Falkner AL, Shaevitz JW, Murthy M. 2022. SLEAP: A deep learning system for multi-animal pose tracking. Nature Methods 19:486–495. DOI: 10.1038/s41592-022-01426-1.

Pfeiffenberger C, Lear BC, Keegan KP, Allada R. 2010. Locomotor activity level monitoring using the *Drosophila* Activity Monitoring (DAM) System. Cold Spring Harbor Protocols 2010. DOI: 10.1101/pdb.prot5518.

Powell G, Tosh CR, Hardie J. 2006. Host plant selection by aphids: Behavioral, evolutionary, and applied perspectives. Annual Review of Entomology 51:309–330. DOI: 10.1146/annurev.ento.51.110104.151107.

Rich JT, Neely JG, Paniello RC, Voelker CCJ, Nussenbaum B, Wang EW. 2010. A practical guide to understanding Kaplan-Meier curves. Otolaryngology–Head and Neck Surgery 143:331–336. DOI: 10.1016/j.otohns.2010.05.007.

Singh VJ, Potdar S, Sheeba V. 2022. Effects of food availability cycles on phase and period of activity-rest rhythm in *Drosophila melanogaster*. Journal of Biological Rhythms 37:528–544. DOI: 10.1177/07487304221111287.

Song Z, Shen J, Liu Q, Zhang W, Ren Z, Yang K, Li X, Liu J, Yan F, Li W, Xing Y, Wu L. 2025. High-throughput end-to-end aphid honeydew excretion behavior recognition method based on rapid adaptive motion-feature fusion. Frontiers in Plant Science 16:1609222. DOI: 10.3389/fpls.2025.1609222.

Tjallingii WF. 1995. Regulation of phloem sap feeding by aphids. In: Chapman R, Boer G eds. Regulatory Mechanisms in Insect Feeding. Springer, Boston, MA, 190–209. DOI: 10.1007/978-1-4615-1775-7_7.

Weinreb C, Pearl JE, Lin S, Osman MAM, Zhang L, Annapragada S, Conlin E, Hoffmann R, Makowska S, Gillis WF, Jay M, Ye S, Mathis A, Mathis MW, Pereira T, Linderman SW, Datta SR. 2024. Keypoint-MoSeq: Parsing behavior by linking point tracking to pose dynamics. Nature Methods 21:1329–1339. DOI: 10.1038/s41592-024-02318-2.

Yu Y, Huang R, Ye J, Zhang V, Wu C, Cheng G, Jia J, Wang L. 2016. Regulation of starvation-induced hyperactivity by insulin and glucagon signaling in adult *Drosophila*. eLife 5:e15693. DOI: 10.7554/elife.15693.

Zadoks JC, Chang TT, Konzak CF. 1974. A decimal code for the growth stages of cereals. Weed Research 14:415–421. DOI: 10.1111/j.1365-3180.1974.tb01084.x.

