## Supplemental Information for "Continuous video tracking reveals daily locomotor rhythms in the aphid pest *Rhopalosiphum padi* when feeding on an artificial diet"

**Supplemental Figure S1. Imaging and tracking consistency between photoperiod treatments and across the recording window.** Representative video frames showing the SLEAP predictions (red points) overlaid on top of each *R. padi* individual in the recording. Visual quality was identical regardless of visible light illumination and SLEAP models can perform well at identifying the abdomens of adults even in the presence of nymphs, honeydew droplets, and exoskeletons. (**A**, **B**) light-dark (LD) video replicate 4: (**A**) the visual quality during the photophase at the onset of the recording on day 1 (hours 0–1, ~ZT 4) and (**B**) at the conclusion of the 96-hour recording window on day 4 (hours 95–96, ~ZT 3). (**C**, **D**) constant darkness (DD) video replicate 6: (**C**) the visual quality during the subjective photophase at the onset of the recording on day 1 (hours 0–1, ~ZT 5) and (**D**) at the conclusion of the 96-hour recording window on day 4 (hours 95–96, ~ZT 4).

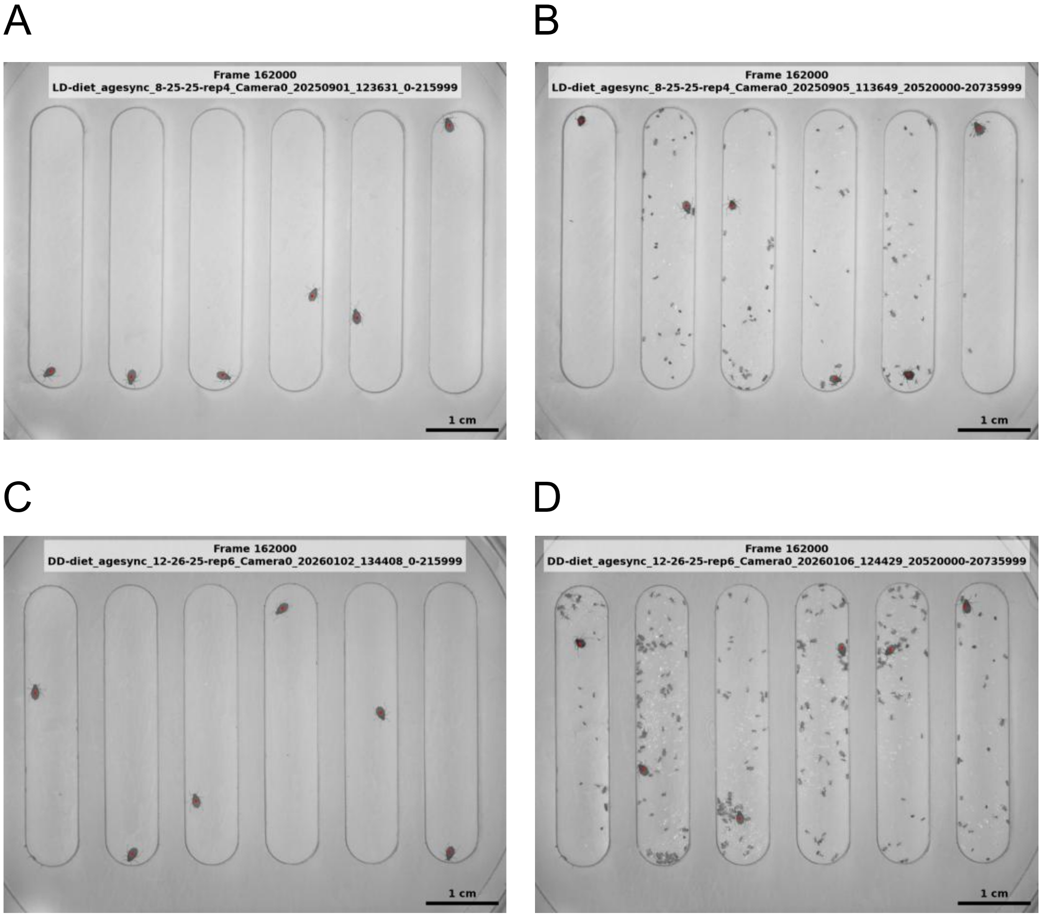

**Supplemental Figure S2. Example of the spatial bounding box segmentation method utilized for identity assignment.** Representative arena frame from light-dark (LD) video replicate 4 (hours 0–1) showing the spatial bounding boxes annotated across the six arena chambers (boxes 1–6, left to right). Because individuals remained physically isolated, identities were assigned after model inference based on the coordinates of each detected abdomen to increase speed.

LD-diet_agesync_8-25-25-rep4_Camera0_20250901_123631_0-215999

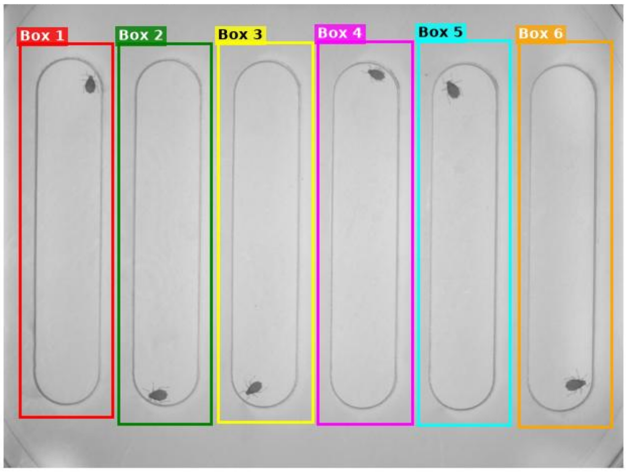

**Supplemental Table S1. Summary table of the video recording datasets and their experimental timeline.**

| Dataset Name | Treatment | Replicate | Date of Age Sync | Rec. Start (Date) | Rec. Start (Time) |
| --- | --- | --- | --- | --- | --- |
| LD-diet_agesync_7-29-25-rep1 | LD | Rep 1 | 7/29/2025 | 8/4/2025 | 12:23:15 |
| LD-diet_agesync_8-8-25-rep2 | LD | Rep 2 | 8/8/2025 | 8/14/2025 | 12:59:19 |
| LD-diet_agesync_8-19-25-rep3 | LD | Rep 3 | 8/19/2025 | 8/25/2025 | 13:17:31 |
| LD-diet_agesync_8-25-25-rep4 | LD | Rep 4 | 8/25/2025 | 9/1/2025 | 12:36:31 |
| LD-diet_agesync_9-11-25-rep5 | LD | Rep 5 | 9/11/2025 | 9/18/2025 | 12:24:03 |
| LD-diet_agesync_9-18-25-rep6 | LD | Rep 6 | 9/18/2025 | 9/24/2025 | 12:42:10 |
| LD-diet_agesync_1-2-26-rep7 | LD | Rep 7 | 1/2/2026 | 1/9/2026 | 12:51:41 |
| LD-diet_agesync_1-23-26-rep8 | LD | Rep 8 | 1/23/2026 | 1/30/2026 | 13:47:13 |
| DD-diet_agesync_10-3-25-rep1 | DD | Rep 1 | 10/3/2025 | 10/9/2025 | 12:54:00 |
| DD-diet_agesync_10-23-25-rep2 | DD | Rep 2 | 10/23/2025 | 10/29/2025 | 12:58:46 |
| DD-diet_agesync_11-17-25-rep3 | DD | Rep 3 | 11/17/2025 | 11/23/2025 | 12:49:46 |
| DD-diet_agesync_11-28-25-rep4 | DD | Rep 4 | 11/28/2025 | 12/4/2025 | 13:21:57 |
| DD-diet_agesync_12-16-25-rep5 | DD | Rep 5 | 12/16/2025 | 12/23/2025 | 13:39:50 |
| DD-diet_agesync_12-26-25-rep6 | DD | Rep 6 | 12/26/2025 | 1/2/2026 | 13:44:08 |
| DD-diet_agesync_2-11-26-rep7 | DD | Rep 7 | 2/11/2026 | 2/18/2026 | 13:16:44 |
| DD-diet_agesync_2-18-26-rep8 | DD | Rep 8 | 2/18/2026 | 2/25/2026 | 13:31:12 |
